# Direct effects of immunosuppressive drugs on respiratory syncytial virus replication in human airway cells

**DOI:** 10.64898/2026.12.07.770469

**Authors:** Christopher Alexander Hinze, Elohor Okpako, Chris Lauber, Bettina Wiegmann, Sibylle Haid, Thomas Pietschmann

**Affiliations:** Department of Respiratory Medicine and Infectious Diseases, Hannover Medical School, Hannover, Germany; Biomedical Research in Endstage and Obstructive Lung Disease Hannover (BREATH), Member of the German Center for Lung Research (DZL), Hannover, Germany; Institute for Experimental Virology, TWINCORE - Centre for Experimental and Clinical Infection Research, a Joint Venture between Helmholtz Centre for Infection Research and the Hannover Medical School, Hannover, Germany; German Center for Infection Research (DZIF), Site Hannover-Braunschweig, Germany; Cluster of Excellence RESIST (EXC 2155), Hannover Medical School, Hannover, Germany; Department of Cardiothoracic, Transplantation, and Vascular Surgery, Hannover Medical School, Hannover, Germany; Lower Saxony Centre for Biomedical Engineering, Implant Research and Development (NIFE), Hannover, Germany

**Keywords:** Respiratory Syncytial Virus, Immunosuppression, Mycophenolate Mofetil, Interferon Signaling, Ribavirin

## Abstract

Respiratory syncytial virus (RSV) can cause severe disease in immunosuppressed patients but the direct effects of maintenance immunosuppressants on RSV replication in human airway epithelium remain poorly defined. We screened seven clinically used immunosuppressant drugs and three commonly co-administered drugs in A549 cells, using ziresovir as an antiviral reference. Mycophenolate mofetil (MMF) was the only compound with selective, concentration-dependent antiviral activity (IC_50_ 1.15 µM at 48 h post-infection; CC_50_ >100 µM; selectivity index >87) whereas the others lacked comparable selective activity up to 100 µM. Using well-differentiated primary human airway epithelial cells, MMF reduced RSV RNA copies by one to two orders of magnitude at concentrations ≥2 µM. Prednisolone increased the proportion of infected A549 cells but did not affect infection in primary airway epithelium. Transcriptome analysis in A549 cells showed that prednisolone suppressed cell cycle and DNA replication programs but left the interferon response to RSV unchanged. In interferon-stimulated response element (ISRE) reporter cells, ribavirin, MMF and its active metabolite mycophenolic acid (MPA) suppressed infection while ISRE activity persisted, and JAK-STAT blockade with ruxolitinib abolished ISRE activity without significantly changing MPA potency. MMF and MPA potentiated ribavirin within a narrow concentration window. These findings identify MMF as the only selectively active compound in this screen, confirm its antiviral activity in a differentiated primary human airway model, and show that MPA activity persists despite JAK.STAT blockade. Concentrations inhibiting RSV in vitro overlap with plasma concentrations measured under standard mycophenolate dosing, although airway tissue concentrations are unknown.

**Highlights:**

- Mycophenolate mofetil was the only selective RSV inhibitor in a ten-drug screen
- IC_50_ of MMF was 1.15 µM in A549 cells, with a selectivity index above 87
- MMF reduced RSV RNA copies in differentiated primary airway epithelium in vitro
- Inhibition occurred within the MPA plasma range measured in transplant patients
- Ruxolitinib did not alter the potency of MPA, suggesting JAK-STAT is not required

## 1. Introduction

Respiratory syncytial virus (RSV) is a major cause of acute respiratory tract infection across the lifespan, with a substantial disease burden among infants, older adults and immunocompromised populations (Kenmoe and Nair, 2024; Paulsen and Danziger-Isakov, 2017; Saeedi et al., 2026). In solid organ and hematopoietic stem cell transplant recipients, RSV can cause progression to lower respiratory tract disease, hospitalization, respiratory failure, and death, with lung transplant recipients representing a particularly vulnerable group (Kenmoe and Nair, 2024; Paulsen and Danziger-Isakov, 2017). A recent systematic review of 36 studies of RSV-infected immunocompromised adults in high-income countries reported hospitalization proportions of 37.7-68.0% among solid organ transplant recipients and 37.5-87.5% among lung transplant recipients (Saeedi et al., 2026). However, the evidence base was dominated by transplant cohorts, particularly hematopoietic stem cell and lung transplant recipients, while data for other immunocompromised populations remain comparatively limited (Saeedi et al., 2026). Moreover, the high background burden of RSV in older adults and the heterogeneity of transplant populations complicate the attribution of severe outcomes to immunosuppression itself (Manuel and Estabrook, 2019; Saeedi et al., 2026). Consequently, the extent to which the type, intensity, and composition of immunosuppressive therapy contribute to RSV disease severity, and whether the burden differs systematically between transplant recipients and other immunocompromised patients, remains incompletely defined (Kenmoe and Nair, 2024; Manuel and Estabrook, 2019; Paulsen and Danziger-Isakov, 2017; Saeedi et al., 2026).

Post-transplant immunosuppression commonly relies on multidrug maintenance regimens comprising a calcineurin inhibitor together with an antiproliferative agent, with or without corticosteroids. Mycophenolate mofetil (MMF) and its active metabolite mycophenolic acid (MPA) are among the most widely used antiproliferative agents in solid organ transplantation (Nelson et al., 2022; Wojciechowski and Wiseman, 2021). MMF is rapidly converted to MPA, a potent inhibitor of inosine monophosphate dehydrogenase (IMPDH), the rate-limiting enzyme in *de novo* guanosine nucleotide biosynthesis. Inhibition of IMPDH preferentially affects activated lymphocytes by limiting intracellular guanine nucleotide pools and thereby suppressing lymphocyte proliferation (Allison and Eugui, 2000). At the same time, depletion of cellular GTP pools can restrict RNA virus replication, making IMPDH an attractive host-directed antiviral target. MPA and related IMPDH inhibitors have consequently demonstrated broad antiviral activity against several RNA viruses *in vitro* (Allison and Eugui, 2000; Huchting, 2020; Sake et al., 2024). The antiviral consequences of pharmacologically induced nucleotide depletion are particularly relevant to RSV, for which therapeutic options remain limited. Ribavirin, a nucleoside analogue with activity against RSV, has historically been used in immunocompromised patients, although its clinical efficacy remains incompletely defined and treatment is limited by toxicity, administration-related difficulties, and the lack of robust randomized evidence in adults (Avery et al., 2020). Current transplant and hematology guidelines therefore reserve ribavirin for selected patients with severe or progressive RSV disease (Koval and Gonzalez, 2024; Manothummetha et al., 2023; Manuel and Estabrook, 2019). Mechanistically, ribavirin can interfere with guanosine nucleotide metabolism, providing a rationale for pharmacological interactions with IMPDH inhibitors (Browne, 1979). In addition, the airway epithelium is not merely a passive target of RSV infection but represents a critical component of the innate antiviral response, including the induction of type I interferon and inflammatory mediators (Glaser et al., 2019; Hijano et al., 2019). Immunosuppressive drugs can therefore influence RSV replication through the cellular pathways they target, as shown for IMPDH inhibitors and for agents acting on other host pathways (Hu et al., 2026; Sake et al., 2024) and may in addition modulate the antiviral response of the epithelium itself.

The limited therapeutic options and recent development of direct-acting RSV antivirals provide an opportunity to investigate these interactions further. Ziresovir is an orally active RSV fusion inhibitor that has demonstrated clinical efficacy in a phase 3 randomized trial in hospitalized children aged 1–24 months but remains investigational for adult treatment (Giesen et al., 2026; Zhao et al., 2024).

Against this clinical background, an important unresolved question is whether commonly used maintenance immunosuppressants directly alter RSV replication in human airway epithelium. Clinical studies of RSV in immunocompromised patients cannot readily distinguish the contributions of the underlying disease, transplant status, comorbidities, and individual immunosuppressive agents to disease severity. Furthermore, it is unclear whether such effects are associated with interferon-responsive signaling pathways or modify the activity of established and emerging RSV antivirals. Thus, we systematically screened seven immunosuppressants and three frequently co-administered drugs for direct effects on RSV infection. We then evaluated MMF activity in differentiated primary human airway epithelium, profiled the transcriptional response to prednisolone with and without infection in A549 cells, investigated whether MPA-mediated antiviral activity was maintained during JAK-STAT blockade, and characterized the interactions of MMF and MPA with ribavirin and the fusion inhibitor ziresovir.

## 2. Methods

### 2.1 Cell lines, virus and compounds

HEp-2 cells (ATCC CCL-23, Manassas, VA, USA) were maintained in Advanced MEM, and A549 (ATCC CCL-185) and A549 ISRE-mScarlet reporter cells (ISRE, interferon-stimulated response element) in F-12K Nutrient Mixture (both Gibco, Thermo Fisher Scientific, Waltham, MA, USA), each supplemented with 10% heat-inactivated fetal calf serum (Capricorn Scientific, Ebsdorfergrund, Germany), 1% non-essential amino acids, 2 mM L-glutamine, 100 U/ml penicillin and 100 µg/ml streptomycin (all Gibco). Cells were kept at 37 °C in a humidified atmosphere containing 5% CO2 and were routinely confirmed to be free of mycoplasma. A549 ISRE-mScarlet cells were kindly provided by Charles M. Rice (The Rockefeller University, New York, NY, USA).

The recombinant GFP-expressing RSV reporter virus rHRSV-A-GFP has been described previously (Rameix-Welti et al., 2014) and is a kind gift of Marie-Anne Rameix-Welti (Institute Pasteur, Paris, France). Virus stocks were produced and titrated as described in the Supplementary Methods. Mycophenolate mofetil, mycophenolic acid, azathioprine, tacrolimus, ciclosporin, everolimus, prednisolone, methotrexate, pantoprazole, torasemide, ramipril and ribavirin were obtained from Sigma-Aldrich (Merck KGaA, Darmstadt, Germany), ruxolitinib from Selleck Chemicals (Houston, TX, USA) and ziresovir from Hölzel Diagnostika (Cologne, Germany). Compounds were dissolved in DMSO to 100 mM stock solutions, ruxolitinib to 10 mM and ziresovir to 1 mM, aliquoted and stored at -20 °C. Working dilutions were prepared freshly in culture medium, and the final DMSO concentration was kept constant at 1% across all conditions including the solvent control. Compound purity was ≥95% as specified by the supplier, determined by HPLC.

### 2.2 Compound screening

A549 cells were seeded in 96-well plates at 1.5 × 10^4^ cells per well the day before infection. Serial five-fold dilutions were prepared in culture medium already containing the virus inoculum, starting at 100 µM. The final DMSO concentration was constant at 1% across all dilutions and in the solvent control, which contained virus and DMSO only. Three technical replicates were analyzed per concentration. Medium was aspirated from the wells and replaced with 100 µl of the respective virus–compound mixture, corresponding to an MOI of 0.5.

For flow cytometric quantification, cells were washed with 100 µl PBS per well and detached with 50 µl trypsin-EDTA for 5 to 10 min at 37 °C. After addition of 100 µl medium, the entire volume was transferred to a 96-well V-bottom plate and centrifuged at 500 × g for 5 min at room temperature. The supernatant was discarded and the cells were resuspended in 100 µl 0.5% paraformaldehyde, then stored at 4 °C until analysis. The proportion of GFP-positive cells was determined on a Spectral Analyzer SA3800 (SONY Biotechnology Inc., San Jose, CA, USA) 24 and 48 h post infection. Results were analyzed using FlowJo version 10.10.0 (FlowJo LLC, Ashland, OR, USA) following the gating strategy shown in Figure S1. For each compound and concentration, the proportion of RSV-infected cells was normalized to the solvent (DMSO) control of the same plate. IC_50_ values were determined by nonlinear regression using a four-parameter logistic model in GraphPad Prism version 10.2.3 (GraphPad Software, Boston, MA, USA). CC_50_ values were obtained in the same way from lactate dehydrogenase (LDH) release data, and selectivity indices were calculated as CC_50_/IC_50_. Compounds not reaching 50% inhibition at the highest concentration tested are reported as inactive.

### 2.3 Cytotoxicity assessment by lactate dehydrogenase release (LDH) assay

Compound cytotoxicity was assessed by quantifying LDH release using the In Vitro Toxicology Assay Kit, lactate dehydrogenase based (TOX7, Sigma-Aldrich, Merck KGaA, Darmstadt, Germany) according to the manufacturer’s instructions.

### 2.4 Drug-drug interaction

A549 cells were seeded in 96-well plates at 1.5 × 10^4^ cells per well and infected 24 h later with rHRSV-A-GFP at an MOI of 0.1. Serial two-fold dilutions of mycophenolate mofetil or mycophenolic acid (0.195– 50 µM) were combined with serial two-fold dilutions of ribavirin (1.56–50 µM) or ziresovir (0.0039– 0.125 µM), each in 9 × 6 matrices. Infection was quantified by live-cell imaging (Incucyte SX5, Sartorius, Göttingen, Germany) at 48 h post infection and expressed as percentage inhibition relative to the infected, solvent-treated control. Synergy, additivity and antagonism were assessed as described previously (Prichard and Shipman, 1990). For each concentration pair, the observed inhibition was compared with the inhibition predicted under Bliss independence, a reference model that assumes the two compounds act through independent mechanisms, so that the fraction of infection remaining under the combination is the product of the fractions remaining under each compound alone. Positive differences indicate inhibition exceeding this prediction, negative differences indicate that one compound reduced the efficacy of the other, and differences close to zero indicate an additive effect.

### 2.5 Dual-reporter assay in A549 ISRE-mScarlet cells

A549 ISRE-mScarlet reporter cells were seeded, treated and infected as described above, with the following modifications. Serial five-fold dilutions were prepared starting at 50 µM for mycophenolate mofetil, mycophenolic acid and ribavirin and at 2 µM for ziresovir, and cells were infected at an MOI of 0.1. Plates were transferred to an Incucyte live-cell imaging system and RSV infection (GFP, green object area) and ISRE reporter activity (mScarlet, orange object area) were recorded in parallel from the same wells every 4 h over 48 h at a 10× magnification. Both channels were quantified as area under the curve and normalized to the infected solvent control of the same plate, calculated in GraphPad Prism. To block the JAK-STAT signaling pathway, cells were pre-incubated with 5 µM ruxolitinib or the corresponding volume of DMSO for 6 h before infection, and ruxolitinib or solvent was maintained at the same concentration for the remainder of the experiment. Wells receiving ruxolitinib or solvent without mycophenolic acid were included as controls. Loss of ISRE reporter activity under ruxolitinib served as the control for effective inhibition of JAK-STAT signaling.

### 2.6 Air-liquid interface culture of primary human bronchial epithelial cells

Primary human airway epithelial cells were obtained from tracheobronchial tissue of adult donors who had provided written informed consent. Sample collection and experimental use were approved by the Ethics Committee of Hannover Medical School (Approval number: 3346/2016) and conducted in accordance with good clinical and ethical practice. Cells were seeded at 3-6 × 10^4^ per insert in 200 µl of differentiation medium onto collagen IV-coated polyester membranes (0.4 µm pore size; Corning 3470, Corning, NY, USA), with 500 µl of the same medium in the basolateral compartment and kept at 37 °C and 5% CO2. Primary cells from six donors were used. Two concentrations (2 µM and 100 µM) and the solvent control were tested in two independent experiments with three donors each, giving six donors in total. The remaining concentrations were tested in a single experiment with three donors. Once the confluent cell layer had closed, typically within two to three days, apical medium was removed to establish air–liquid interface conditions. Barrier integrity was verified at this point and inserts permitting basolateral-to-apical leakage were excluded. Basolateral medium was renewed at two- to three-day intervals until full differentiation. Mucus was cleared weekly by two sequential apical rinses with 200 µl HBSS, each followed by a short incubation and complete aspiration.

### 2.7 Compound treatment, infection and RNA extraction

MMF and prednisolone were prepared at final working concentrations in differentiation medium containing 1% DMSO, dispensed at 500 µl per well into 24-well plates and equilibrated to 37 °C. Fully differentiated inserts were rinsed twice apically with 200 µl HBSS and transferred into the compound-containing plates. Cultures were then inoculated apically with 2 × 10^5^ TCID50 of rHRSV-A-GFP in 100 µl per insert. After 2 h the inoculum was aspirated. Compound was re-applied basolaterally after 24 h. At the end of the observation period, inserts were transferred to fresh plates, rinsed and lysed by addition of 100 µl homogenization buffer supplemented with β-mercaptoethanol (1:100). After 10 min at room temperature, 50 µl lysis buffer was added, the lysate was resuspended, transferred to microcentrifuge tubes and stored at −70 °C until RNA extraction using the NucleoSpin RNA kit (Macherey-Nagel, Düren, Germany) according to the manufacturer’s instructions. Basolateral medium was used for lactate dehydrogenase measurement.

### 2.8 Quantification of RSV and GAPDH RNA by RT-qPCR

RSV-A and GAPDH RNA were quantified in cell lysates by duplex one-step probe-based RT-qPCR using the Luna Probe One-Step RT-qPCR 4X Mix with UDG (New England Biolabs, Ipswich, MA, USA), with primers and probes targeting a conserved region of the RSV-A nucleoprotein (N) gene and human GAPDH (Table S1). Each 20 µl reaction contained 2 µl of RNA, 0.4 µM of each primer and 0.075 µM of each probe. Reactions were run in technical duplicates in 96-well format on a LightCycler 96 (Roche Diagnostics, Mannheim, Germany), with 25 °C for 30 s for carry-over prevention, 55 °C for 10 min for reverse transcription, 95 °C for 1 min, and 45 cycles of 95 °C for 10 s and 55 °C for 30 s, with fluorescence acquired at the end of each annealing and extension step in the FAM channel for RSV-A and the LC640 channel for GAPDH. Absolute quantification was performed against ten-fold serial dilutions of an RSV-A standard spanning 10^2^ to 10^7^ copies, run in duplicate on every plate alongside a GAPDH standard over the same range and no-template controls. Copy numbers were normalized to one µg GAPDH.

### 2.9 Statistical analysis

Unless stated otherwise, data are shown as mean ± standard deviation of three independent experiments, with individual values plotted where applicable. Technical replicates within an experiment were averaged to yield a single value per experiment, so that n refers to independent biological replicates and not to technical replicates. For experiments in differentiated primary airway epithelial cells, each donor was treated as an independent biological replicate, and the number of donors is given in the respective figure legend. IC_50_ and CC_50_ values were obtained by four-parameter logistic regression. RSV RNA copies in air–liquid interface cultures were log_10_-transformed and compared with the solvent control by one-way ANOVA with Dunnett’s correction for multiple comparisons. Drug interactions were evaluated as described in section 2.4 and are reported descriptively without inferential testing. A two-sided P value below 0.05 was considered significant. All analyses were performed in GraphPad Prism version 10.2.3. Statistical analysis of the RNA sequencing data is described in the Supplementary Methods.

## 3. Results

### 3.1 Screening of immunosuppressants and comedications for influence on RSV replication

A549 cells were treated with seven immunosuppressants, three frequently co-administered non-immunosuppressive drugs, or the fusion inhibitor ziresovir as an antiviral reference, and infected with rHRSV-A-GFP (Figure 1, Figure S2, Table 1). MMF was the only compound with concentration-dependent, selective antiviral activity (IC_50_ 1.15 µM at 48 hours post infection (hpi), CC_50_ >100 µM, SI >87). Tacrolimus and everolimus reduced infection only near their cytotoxic thresholds (CC_50_ 97.5 and 63 µM, respectively) without reaching a defined IC_50_, and ciclosporin, azathioprine, methotrexate, pantoprazole, ramipril and torasemide were inactive up to 100 µM 48 hpi (Table 1). Prednisolone consistently increased the proportion of infected cells at 48 hpi compared to the solvent control (Figure 1E, F).

**Table 1.** Antiviral activity and cytotoxicity of the analyzed compounds against respiratory syncytial virus infection in A549 cells at 48 h post infection.

| **Compound** | **Class / mode of action** | **IC<sub>50</sub> (µM)** | **CC<sub>50</sub> (µM)** | **SI** |
|---|---|---|---|---|
| Mycophenolate mofetil | IMPDH inhibitor | 1.15 | >100 | >87 |
| Azathioprine | Purine antimetabolite | – | >100 | – |
| Tacrolimus | Calcineurin inhibitor (FKBP12) | – | 97.5 | – |
| Ciclosporin | Calcineurin inhibitor (cyclophilin) | – | >100 | – |
| Everolimus | mTOR inhibitor | – | 63 | – |
| Prednisolone | Glucocorticoid | – | >100 | – |
| Methotrexate | Folate analogue | – | >100 | – |
| Pantoprazole | Proton pump inhibitor | – | >100 | – |
| Ramipril | ACE inhibitor | – | >100 | – |
| Torasemide | Loop diuretic | – | >100 | – |

Values are from 3 independent experiments; each performed in technical triplicate. IC<sub>50</sub> and CC<sub>50</sub> were determined by four-parameter logistic regression. SI was calculated as CC<sub>50</sub>/IC<sub>50</sub>. –, no 50% effect at the highest concentration tested.
*Abbreviations:* ACE, angiotensin-converting enzyme; CC<sub>50</sub>, 50% cytotoxic concentration; FKBP12, FK506-binding protein 12; IC<sub>50</sub>, 50% inhibitory concentration; IMPDH, inosine monophosphate dehydrogenase; mTOR, mechanistic target of rapamycin; RSV, respiratory syncytial virus; SI, selectivity index.

**Figure 1.**
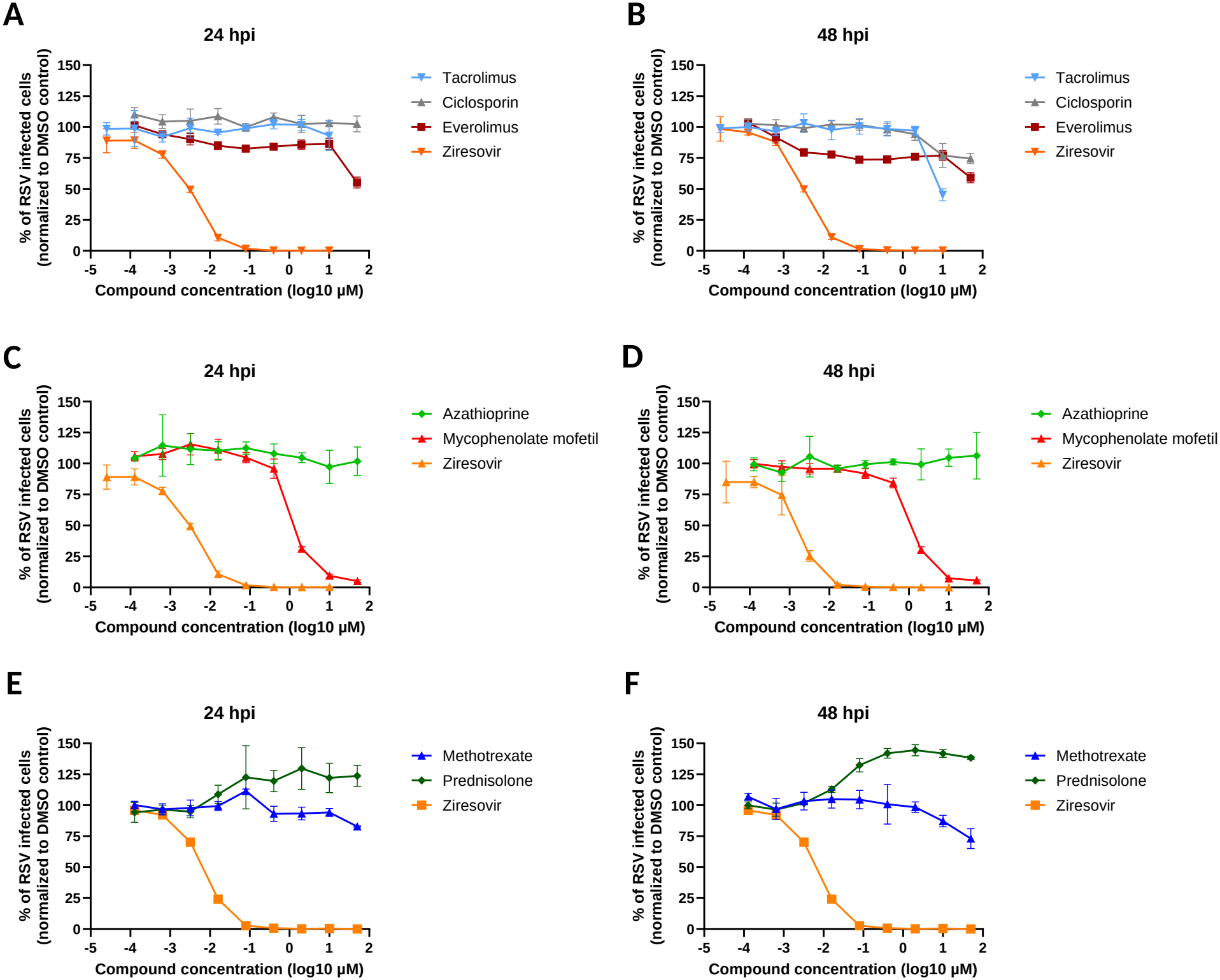
Screening of immunosuppressive drugs for their effect on RSV infection/replication in A549 cells. A549 cells were treated with serial dilutions of the respective compound and infected with rHRSV-A-GFP at an MOI of 0.5. The proportion of RSV-infected cells was quantified by flow cytometry at 24 and 48 h post infection (hpi). Dose-response curves for seven immunosuppressive drugs at 24 hpi (A, C, E) and 48 hpi (B, D, F) are depicted. The percentage of RSV-infected cells is shown relative to the solvent (DMSO) control. The RSV fusion inhibitor ziresovir was included as an antiviral reference in every experiment. Data are shown as mean ± SD of n = 3 independent experiments. Compound concentrations are given on a log10 scale (µM). hpi, hours post infection; MOI, multiplicity of infection.

### 3.2 Effect of MMF and prednisolone on RSV replication in differentiated human airway epithelium

In air-liquid interface cultures of differentiated primary human airway epithelium from up to six donors, MMF reduced RSV RNA copies by one to two orders of magnitude at concentrations ≥2 µM (P ≤ 0.01), with no significant effect at 0.1-1 µM (Figure 2A). In differentiated primary epithelium, prednisolone did not significantly alter RSV RNA copies at any concentration (Figure 2B), in contrast to the increased proportion of infected cells observed in A549 monolayers (Figure 1E, F). mRNA sequencing of A549 cells treated with prednisolone or solvent and either infected with rHRSV-A-GFP or left uninfected showed a response led by the glucocorticoid receptor target genes FKBP5, SERPINE1, DDIT4, ZBTB16 and PDK4, together with suppression of DNA replication and mitotic chromosome segregation programs, including MCM2–MCM7, CDC45, CDT1, PLK1, AURKB, CDK1 and CCNB1, equally in infected and uninfected cells. RSV infection induced a type I interferon signature, with IFNB1 and the interferon-stimulated genes OAS2, OASL, IFI27, IFIT2 and ISG15 among the most strongly induced genes. Prednisolone left this signature unchanged in terms of both the magnitude of individual interferon-stimulated genes and enrichment analysis. The direct contrast of treated versus untreated infected cells revealed no interferon-related terms in either direction (Figure S3).

**Figure 2.**
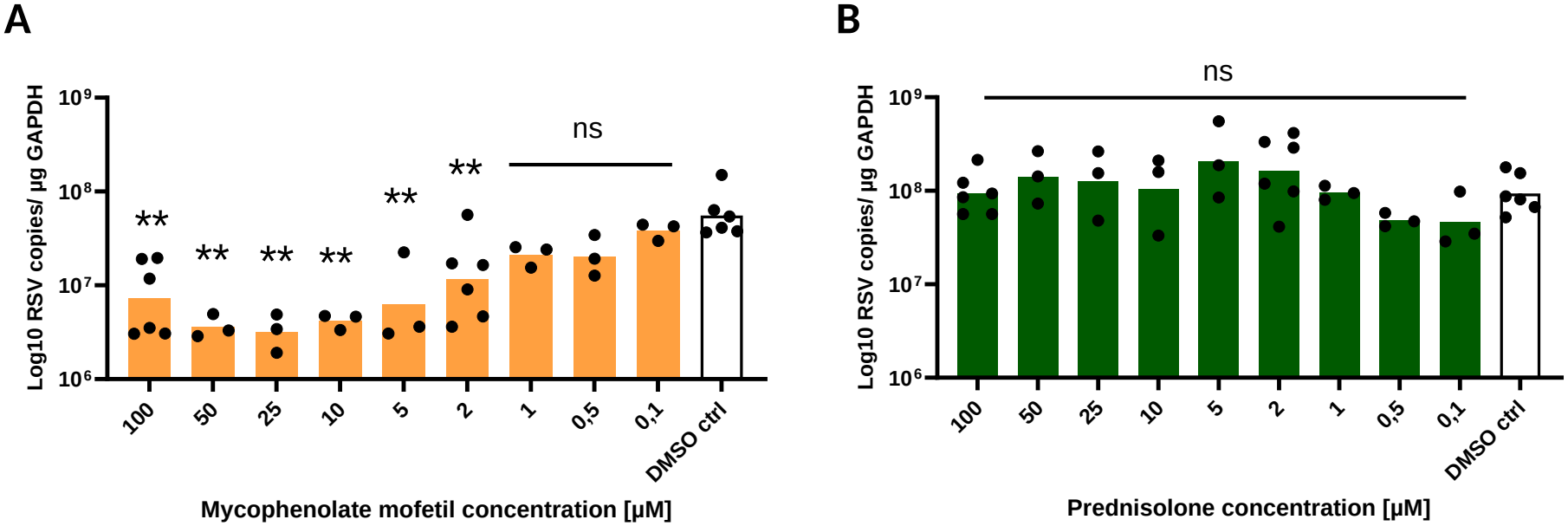
Effect of mycophenolate mofetil and prednisolone on RSV infection in primary human airway epithelial cells. Primary human airway epithelial cells cultured under air-liquid interface conditions were treated basolaterally with serial dilutions of mycophenolate mofetil (A) or prednisolone (B) and infected apically with 2×10^5^ TCID50 of rHRSV-A-GFP in 100 µl per insert. Cells were lysed 48 h post infection, total RNA was isolated and RSV RNA copies were quantified by RT-qPCR, normalized to one µg GAPDH and shown on a log10 scale. Each symbol represents one donor and corresponds to the mean of technical duplicates. For 100 µM, 2 µM and the solvent control, two independent experiments were performed with cells from three donors each. All other concentrations were tested in cells of three donors. Bars indicate the mean across donors ± SD. Statistical significance versus the DMSO control was assessed by one-way ANOVA with Dunnett’s multiple comparison test (ns, not significant; *P ≤ 0.05; **P ≤ 0.01; ***P ≤ 0.001; ****P ≤ 0.0001). DMSO, dimethyl sulfoxide.

### 3.3 RSV infection/replication and ISRE reporter activity in the presence of IMPDH inhibition

To test whether the antiviral effect of IMPDH inhibitors (MMF, MPA) and ribavirin requires interferon signaling, we used A549 ISRE-mScarlet reporter cells, in which an mScarlet transgene under the control of an interferon-stimulated response element reports transcriptional output downstream of interferon receptor engagement, read in parallel with the GFP signal of the reporter virus from the same wells. MMF and MPA suppressed the viral signal to background while ISRE reporter activity remained at the level of the infected solvent control across the entire concentration range (Figure 3A, B). Under ribavirin, the viral signal was likewise suppressed, whereas ISRE activity increased slightly (Figure 3C, black squares). As an antiviral control with a different mode of action, ziresovir reduced the viral and the ISRE signal in parallel in a concentration-dependent manner (Figure 3D). In the presence of ruxolitinib, ISRE reporter activity was reduced to approximately 3.5% of the infected control across all conditions while the concentration-response of MPA was comparable (IC_50_ 0.31 versus 0.23 µM; Figure 3E, F).

**Figure 3.**
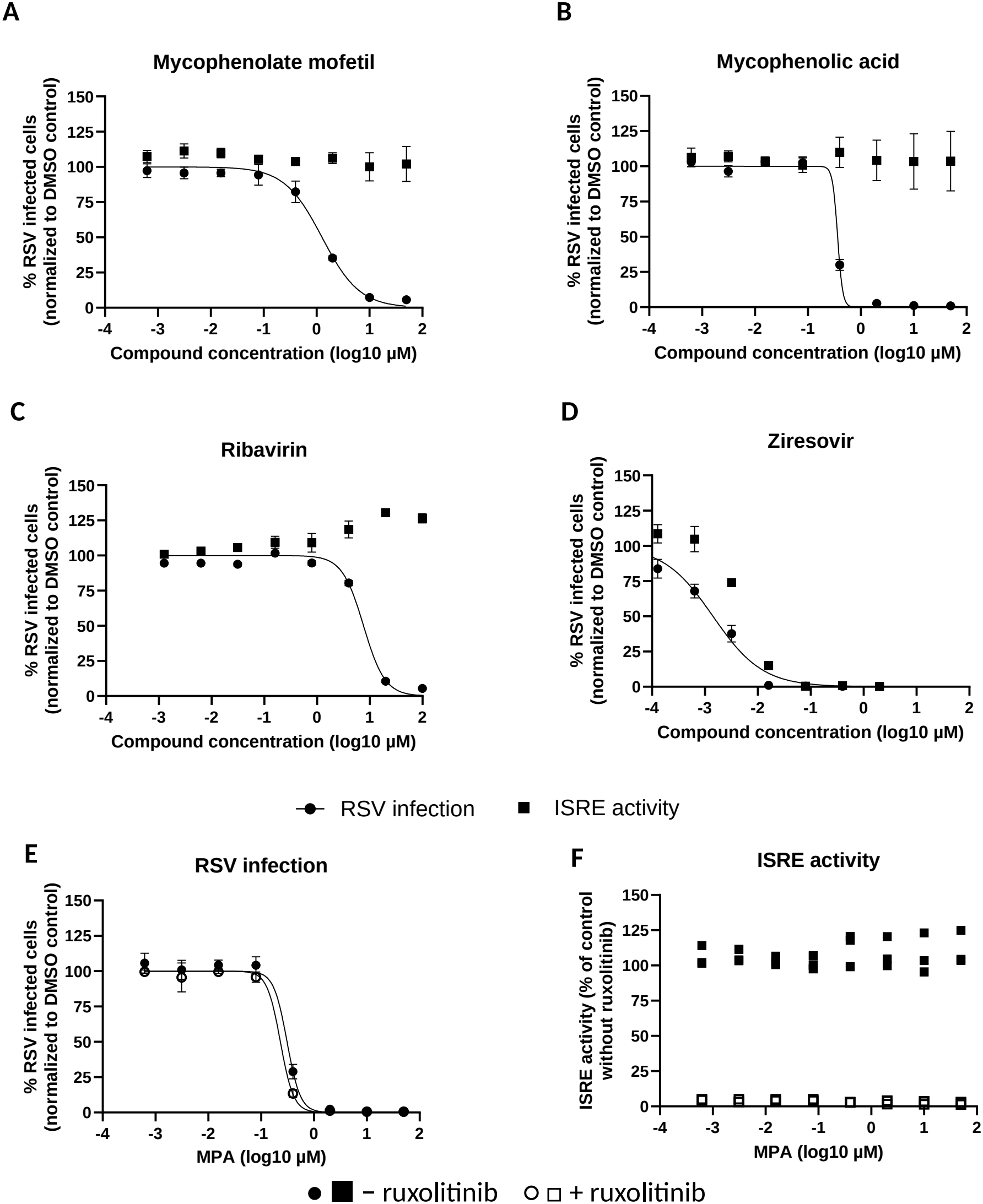
RSV infection and ISRE reporter activity in A549 reporter cells. A549 ISRE-mScarlet reporter cells were infected with rHRSV-A-GFP at an MOI of 0.1 and treated with serial dilutions of the indicated compounds. RSV infection (GFP; black and white circles) and ISRE reporter activity (mScarlet; black and white squares) were recorded in parallel in the same wells by live-cell imaging and quantified as area under the curve over 48 h. For both readouts, the area under the curve is expressed as a percentage of the infected solvent control, and the y-axis in (A–E) applies to both channels. (A–D) Dose-response curves for mycophenolate mofetil (A), mycophenolic acid (B), ribavirin (C) and ziresovir (D), with both channels normalized to the infected solvent control of the same experiment. (E, F) Cells were pre-incubated with 5 µM ruxolitinib or solvent for 6 h prior to infection and treated with serial dilutions of mycophenolic acid. (E) RSV infection, with each condition normalized to its own infected solvent control. (F) ISRE reporter activity, with both conditions normalized to the infected solvent control without ruxolitinib; symbols show individual experiments. Unless stated otherwise, data are shown as mean ± SD of n = 3 independent experiments. AUC, area under the curve; ISRE, interferon-stimulated response element; MOI, multiplicity of infection; MPA, mycophenolic acid.

### 3.4 Drug interaction analysis of MMF and MPA with ribavirin and ziresovir

To test drug-drug interactions, we analyzed RSV infection after treatment with MMF or MPA (0.195–50 µM) combined with ribavirin (1.56–50 µM) or the fusion inhibitor ziresovir (0.0039–0.125 µM) in 9 × 6 concentration matrices (Prichard and Shipman, 1990). Positive interaction scores indicate an antiviral effect greater than predicted from the single agents, scores near zero an additive effect that is predictable from the single agents, and negative scores an antagonistic effect, in which one compound reduced the antiviral efficacy of the other. MMF and ribavirin produced positive interaction scores within a narrow concentration window (maximum 27 at 0.78 µM MMF and 25 µM ribavirin), as did MPA and ribavirin (maximum 21 at 0.39 µM MPA and 25 µM ribavirin; Figure 4A, B). Combinations of either compound with ziresovir produced scores between −7 and 0 for MMF and between −2 and +1 for MPA (Figure 4C, D).

**Figure 4.**
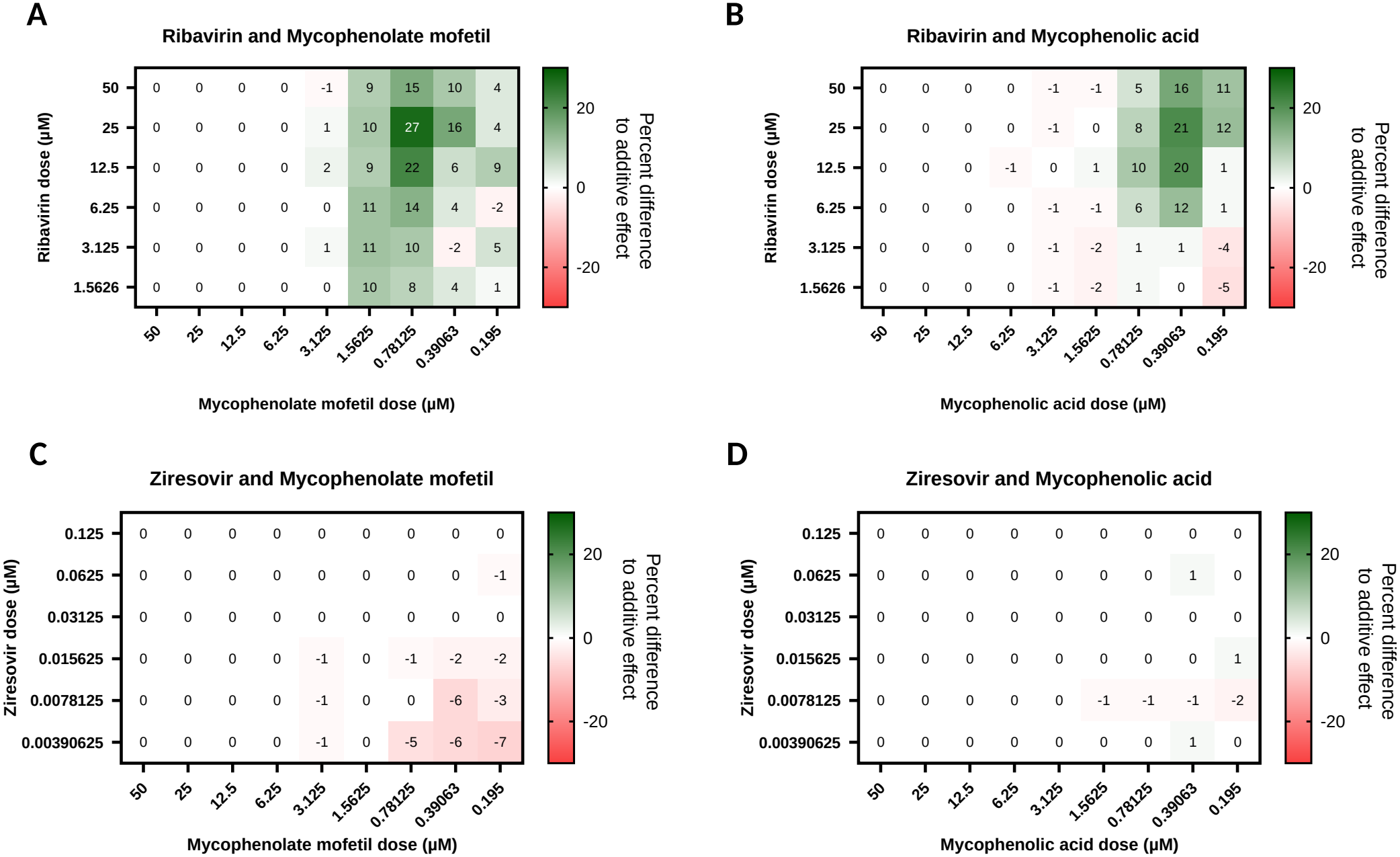
Drug interaction analysis of mycophenolate mofetil and mycophenolic acid combined with ribavirin or ziresovir against RSV in A549 cells. A549 cells were infected with rHRSV-A-GFP at an MOI of 0.1 and treated with two-drug combinations arranged in a checkerboard format. Serial two-fold dilutions of mycophenolate mofetil (MMF) or mycophenolic acid (MPA) (0.195–50 µM) were combined with serial two-fold dilutions of ribavirin (1.56–50 µM) or ziresovir (0.0039–0.125 µM). Infection was quantified by live cell imaging at 48 h post infection and the percentage of inhibition relative to the infected, solvent-treated control was determined for each combination and for both compounds alone. Drug–drug interaction scores were calculated according to Prichard and Shipman (1990) as the difference between the inhibition observed under the combination and the inhibition predicted from the two single-agent effects under Bliss independence. In each matrix, the value and color of a cell represent the interaction score for the corresponding compound pair. Positive values indicate inhibition exceeding the prediction from the single agents and negative values indicate that one compound reduced the efficacy of the other. (A) Ribavirin combined with MMF. (B) Ribavirin combined with MPA. (C) Ziresovir combined with MMF. (D) Ziresovir combined with MPA. Values are means of three independent experiments. MOI, multiplicity of infection; MMF, mycophenolate mofetil; MPA, mycophenolic acid.

## 4. Discussion

Among seven immunosuppressants and three frequently co-administered drugs screened for direct effects on RSV infection, MMF was the only compound with selective antiviral activity, reproduced in differentiated primary human airway epithelium. In ISRE reporter cells, MMF and MPA suppressed infection while ISRE reporter activity was maintained, and blockade of JAK-STAT signaling with ruxolitinib left the antiviral potency of MPA unchanged, indicating that the antiviral effect does not require interferon signaling. Both compounds potentiated ribavirin within a narrow concentration window. Prednisolone increased the proportion of infected A549 cells but did not alter RSV RNA copies in differentiated epithelium.

Most of the immunosuppressants tested were inactive, although several have been reported to influence respiratory viruses. Ciclosporin inhibits diverse coronaviruses *in vitro*, an effect that tacrolimus does not reproduce (de Wilde et al., 2011; Softic et al., 2020). Everolimus, an mTOR inhibitor (Huynh et al., 2021), has been reported to inhibit several viruses including RSV (Murray et al., 2012), although the evidence for mTOR inhibitors is inconsistent (Huang et al., 2017; Kindrachuk et al., 2015). Everolimus reduced RSV RNA in Vero E6 cells pre-treated overnight and treated throughout a three-day experiment, whereas rapamycin increased production of infectious progeny in human A549 cells infected with clinical isolates (Huynh et al., 2021). Our screen used A549 cells with treatment starting simultaneously with infection and quantified infected cells at 24 and 48 h, and under these conditions everolimus altered RSV infection in neither direction. Tacrolimus likewise did not reduce RSV infection at non-cytotoxic concentrations. Prednisolone increased the proportion of RSV-infected A549 cells, potentially reflecting its effects on cell-cycle and DNA-replication programs observed by RNA sequencing. The same mechanism would explain why the increase was absent in differentiated epithelium, where suppression of proliferative programs has little consequence. A blunted interferon response is not supported by our data, as the interferon-stimulated genes induced by RSV were induced to the same extent under prednisolone. Dexamethasone has been reported to increase RSV infection *in vitro* and delay viral clearance in mice (McAllister et al., 2020), whereas other studies have described no relevant effect of hydrocortisone on RSV replication (Hinzey et al., 2011). For these drugs the elevated RSV burden in immunosuppressed patients is therefore more readily attributed to impaired systemic immune control than to increased permissiveness of the airway epithelium {Saeedi, 2026 #146;Nordlander, #255}. IMPDH inhibition is thus the only mechanism among the drugs tested here that acts at the level of the infected cell.

This is consistent with the pharmacology of MPA, which inhibits IMPDH and suppresses *de novo* guanine nucleotide biosynthesis (Allison and Eugui, 2000; Huchting, 2020). Recent RSV drug-repurposing studies have identified IMPDH inhibitors among compounds with antiviral activity in cell-based systems (Sake et al., 2024).

More recently, Hu et al. identified MMF and MPA as enhancers of ribavirin activity against RSV, linking this interaction to IMPDH inhibition and GTP depletion (Hu et al., 2026). In their combination-focused approach, MMF (0.11 µM) and ribavirin (3.3 µM) did not significantly reduce infection as single agents, whereas the combination did (Hu et al., 2026). Our findings extend these observations by demonstrating pronounced, concentration-dependent inhibition of RSV replication by MMF as a single agent in differentiated primary human airway epithelium. MMF reduced RSV RNA copies by one to two orders of magnitude at concentrations ≥2 µM, whereas no significant effect was observed at 0.1–1 µM. The differences between the studies may reflect, at least in part, the concentration ranges investigated. The clinical relevance of these findings requires cautious interpretation. Although therapeutic drug monitoring commonly targets predose plasma concentrations of MPA of approximately 1.0–3.5 mg/L (about 3–11 µM) (Kuypers et al., 2010), these concentrations cannot be directly equated with the nominal MMF concentrations tested in airway epithelial cultures. Whether pharmacologically active concentrations of MMF or MPA are achieved in the human airway epithelium during maintenance immunosuppression remains unknown.

Similar antiviral effects of MMF and MPA have been reported against seasonal coronaviruses and SARS-CoV-2 (Kato et al., 2020; Wu et al., 2025), human metapneumovirus (Bergh et al., 2022), influenza A and B viruses (To et al., 2016) and parainfluenza viruses (Uematsu et al., 2019), and in several of these systems the effect was reversed by guanosine supplementation (Bergh et al., 2022; To et al., 2016), supporting nucleotide depletion as the shared mechanism across respiratory RNA viruses.

Both MMF and MPA potentiated ribavirin within a narrow concentration window, whereas their combinations with ziresovir remained additive across all concentrations. Potentiation of ribavirin was also reported by Hu et al., who attributed it to IMPDH inhibition and GTP depletion (Hu et al., 2026). Mechanistic convergence is plausible, as ribavirin itself is an IMPDH inhibitor (Graci and Cameron, 2006) and a reduced intracellular GTP pool is expected to favor incorporation of ribavirin triphosphate into nascent viral RNA. Comparable interactions between MPA or MMF and ribavirin have been described for influenza A virus (Ai et al., 2026) and for morbilliviruses (Chang et al., 2018). Transplant recipients receiving MMF may be given ribavirin for clinically significant RSV infection and reducing ribavirin doses would be attractive given its uncertain benefit and toxicity in this population (Manothummetha et al., 2023; Saeedi et al., 2026), but the narrow window makes this uncertain without pharmacokinetic and clinical validation. The absence of antagonism with ziresovir is the more immediately actionable observation, indicating that maintaining exposure to antimetabolites is unlikely to compromise the efficacy of fusion inhibitors.

In other systems, the antiviral activity of IMPDH inhibitors has been linked to interferon-stimulated gene expression. In RSV-infected epithelial cells, ribavirin was reported to potentiate virus-induced ISRE activity and STAT1 binding while reducing IFN-β expression (Zhang et al., 2003), and in hepatitis C virus replicon systems MPA induced multiple ISGs including IRF1, knockdown of which partially reversed its antiviral effect (Ye et al., 2012). Nucleotide synthesis inhibitors are recognized among the stimuli that induce ISGs independently of interferon (Swaraj and Tripathi, 2024). We found no corresponding contribution in our system. ISRE reporter activity remained stable while MMF, MPA and ribavirin suppressed replication, and ruxolitinib reduced ISRE activity without altering the potency of MPA. IMPDH inhibition therefore restricts RSV replication without requiring JAK-STAT-dependent interferon signaling, a dependence that had not previously been tested directly. The same conclusion follows from the mechanistic study of MMF in RSV that attributed the effect to GTP depletion based on guanosine rescue and IMPDH2 knockdown (Hu et al., 2026). As ruxolitinib acts at the interferon receptor, interferon-independent ISG induction cannot be excluded.

Several limitations apply to this study. The mechanistic work, including the ruxolitinib intervention, was performed in A549 monolayers, and ruxolitinib was tested with MPA alone, so its extension to MMF rests on MPA being the active metabolite and not on direct data. All experiments used a single recombinant RSV-A reporter strain. Intracellular guanine nucleotide concentrations and IMPDH target engagement were not measured, leaving the nucleotide-depletion mechanism inferential. The drug-interaction analysis was performed *in vitro* and cannot account for systemic pharmacokinetics, tissue distribution or patient-specific toxicity.

In summary, the screen identified MMF as the only compound with selective direct activity against RSV, reproduced in differentiated primary human airway epithelium and occurring at concentrations within the range measured in transplant recipients under maintenance therapy. Ruxolitinib did not influence MPA antiviral activity, placing it outside the JAK-STAT-dependent interferon pathway and narrowing the mechanistic options to nucleotide depletion. The absence of antagonism with ziresovir indicates that continuous mycophenolate exposure is unlikely to compromise fusion inhibitor efficacy, whereas the potentiation of ribavirin was confined to a narrow concentration window and does not yet support a ribavirin-sparing strategy. Transplant recipients nonetheless remain at high risk of severe RSV disease despite this exposure, and the question these data raise is whether reducing antimetabolite dosing during acute infection removes a component of epithelial antiviral control.

## 5. Acknowledgements

The authors thank M.-A. Rameix-Welti for providing the recombinant rHRSV-A-GFP reporter virus and Charles M. Rice who kindly provided the A549 ISRE-mScarlet reporter cell line. We thank the donors of the primary airway epithelial cells.

## 8. CRediT authorship contribution statement

CAH: Conceptualization, Investigation, Formal analysis, Visualization, Writing - original draft, Writing - review & editing, Funding acquisition. EO: Formal analysis, Software, Data curation and Visualization. CL: Formal analysis, Software, Data curation and Visualization, Supervision. BW: Investigation, Writing – review & editing. SH: Conceptualization, Investigation, Formal analysis, Visualization, Writing – review & editing, Funding acquisition. TP: Conceptualization, Supervision, Resources, funding acquisition, Writing - review & editing.

## 10. Data availability

RNA sequencing data will be deposited in the NCBI Gene Expression Omnibus and the accession number will be provided upon peer-reviewed publication. All other data supporting the findings of this study are available from the corresponding author on reasonable request.

## 11. Declaration of Generative AI and AI-assisted technologies in the writing process

During the preparation of this work, Claude (Anthropic) was used to improve the readability and language of the manuscript. After using this tool/service, the authors reviewed and edited the content as needed and take full responsibility for the content of the publication.

