## Supplementary Methods, Table S1 and Figures S1-S3 for "Direct effects of immunosuppressive drugs on respiratory syncytial virus replication in human airway cells"

### Supplement Methods

#### Determination of virus titers

HEp-2 cells were seeded into 96-well plates at $1.5 \times 10^4$ cells per well in 100 µl and cultured for 24 h. Virus stocks were titrated in six-fold serial dilutions by adding 20 µl of virus to the first row and transferring 20 µl stepwise to the subsequent rows, using fresh pipette tips at every step to avoid carry-over. Plates were incubated for 24 h at 37 °C.

Cells were then fixed with 50 µl ice-cold methanol per well for at least 15 min and washed twice with PBS. The RSV phosphoprotein was detected with an unpurified mouse hybridoma supernatant (clone D26G6C5) diluted 1:200 in PBS, applied at 35 µl per well for 45 min at room temperature on a shaker. After three washes with PBS, bound antibody was detected with an HRP-conjugated anti-mouse secondary antibody (Sigma-Aldrich, A4416) diluted 1:200 in PBS, 35 µl per well for 60 min at room temperature on a shaker. Following three further PBS washes, peroxidase activity was visualized with a freshly prepared 3-amino-9-ethylcarbazole substrate in acetate buffer containing $H_2O_2$, filtered through a 0.45 µm membrane and applied at 35 µl per well for approximately 5 min. The reaction was stopped by removing the substrate and adding water.

Wells containing RSV P-positive cells were scored by light microscopy and titers were calculated as the 50% tissue culture infectious dose per milliliter ($TCID_{50}$/ml) according to Spearman and Kärber.

#### Virus propagation

HEp-2 cells were seeded in 15 cm dishes at $5 \times 10^6$ cells per dish and incubated overnight under standard culture conditions. Cells were inoculated with rHRSV-A-GFP at an MOI of 0.005 in 5 ml medium for 6h, after which the inoculum was replaced with 20 ml fresh medium. Cultures were maintained for 3 to 6 days until pronounced syncytium formation was evident, with a medium change every third day for incubations exceeding 3 days.

Eight hours before harvesting the cells were overlaid with 10 ml fresh medium and incubated, after which 5 ml of this supernatant was collected. The remaining cells were scraped into the residual 5 ml of medium, transferred to 50 ml tubes and vortexed for 5 min to release cell-associated virus. All preparations were clarified at 1,000 × g for 10 min at 4 °C, aliquoted at 500 µl in culture medium, snap-frozen in liquid nitrogen and stored at −80 °C. Titers were determined by $TCID_{50}$ assay as described above.

#### RNA sequencing and differential expression analysis

##### Sample preparation and sequencing

A549 cells were seeded in 12-well plates at $1 \times 10^5$ cells per well and cultured for 24 h. Cells were then infected with rHRSV-A-GFP at an MOI of 0.5 or left uninfected and treated with 50 µM prednisolone or the corresponding volume of DMSO, resulting in four conditions: solvent control (Control), prednisolone alone (Pred), RSV infection alone (RSV) and RSV infection with prednisolone (Pred_RSV). Each condition was prepared in three wells, yielding 12 samples. At 48 h post infection, cells were lysed directly in the well with the lysis buffer of the NucleoSpin RNA kit (Macherey-Nagel, Düren, Germany) and total RNA was extracted according to the manufacturer’s instructions. RNA concentration and purity were determined spectrophotometrically on a NanoDrop spectrophotometer (Thermo Fisher Scientific, Waltham, MA, USA). Sequencing libraries were prepared from poly(A)-selected mRNA and sequenced on a NovaSeq X (Illumina, San Diego, CA, USA) in paired-end mode with a read length of 150 bp, to a depth of approximately 30 million read pairs per sample. Library preparation and sequencing were performed by the Genome Analytics core facility of the Helmholtz Centre for Infection Research, Braunschweig, Germany.

#### Read Quantification and Gene-Level Summarization

Sequencing reads were quantified at the transcript level using Salmon (v1.10.3)(Patro et al., 2017). Transcript-level abundance estimates were imported into R (v4.6.1) using the tximport package (v1.40.0) with countsFromAbundance = 'lengthScaledTPM', ignoring transcript version numbers (Soneson et al., 2015). Transcripts were mapped to gene identifiers using a transcript-to-gene reference extracted from the Ensembl human database (release 109, EnsDb AH109606) via AnnotationHub and ensembldb.

#### Differential Gene Expression Analysis

Differential gene expressions were performed using DESeq2 (v1.52.0) (Love et al., 2014). Lowly expressed genes were removed prior to analysis by filtering out any gene with a total count sum of 10 or fewer across all 12 samples (rowSums(counts(dds)) > 10). The experimental condition was modelled as a single-factor design (design = ~ Condition) across four groups (Control, Pred, RSV, and Pred_RSV; n=3 biological replicates per group), with Control set as the reference level. Pairwise contrasts were extracted using the Wald test for:

Pred vs. Control (DMSO)

Pred_RSV vs. RSV

RSV vs. Control (DMSO)

p-values were adjusted for multiple testing using the default Benjamini–Hochberg false discovery rate (FDR) procedure with a significance threshold of $\alpha=0.05$. Ensemble gene identifiers were mapped to HGNC gene symbols using org.Hs.eg.db (v3.23.1). Genes lacking annotated symbols were removed. Differentially expressed genes were defined by an adjusted $p < 0.05$ and $|\log_2 FC| > 1.0$.

#### Visualization of Differentially Expressed Genes

Volcano plots of $\log_2$ fold changes versus $-\log_{10}$(adjusted p-values) were generated using EnhancedVolcano (v1.30.0), highlighting significant genes using cutoffs of adjusted $p < 0.05$ and $|\log_2 FC| > 1.0$.

#### Gene Set Enrichment Analysis

Gene set enrichment analysis (GSEA) was performed using the gseGO function from clusterProfiler (v4.20.0) (Wu et al., 2021) against Gene Ontology Biological Process (GO-BP) terms. Duplicate gene symbols were removed, and genes were ranked in descending order by their $\log_2$ fold change. Gene set sizes were bounded between 10 and 500 genes. Enriched terms were identified at a significance cutoff of nominal $p<0.05$. Enrichment results were split by direction of regulation (activated vs. suppressed) and visualized as dot plots using the enrichplot package.

**Table S1.** Primers and probes used for RT-qPCR.

| Name | Target | Type | Sequence (5′–3′) |
| --- | --- | --- | --- |
| GAPDH_s | GAPDH | Forward primer | GAAGGTGAAGGTCGGAGTC |
| GAPDH_as | GAPDH | Reverse primer | GAAGATGGTGATGGGATTTC |
| GAPDH probe | GAPDH | Probe | LC640-CAAGCTTCCCGTTCTCAGCCT-BBQ |
| RSV-A_s | RSV-A | Forward primer | AGATCAACTTCTGTCATCCAGCAA |
| RSV-A_as | RSV-A | Reverse primer | TTCTGCACATCATAATTAGGAG |
| RSV-A probe | RSV-A | Probe | 6FAM-CACCATCCAACGGAGCACAGGAGAT-BBQ |

*Abbreviations:* 6FAM, 6-carboxyfluorescein; as, antisense; BBQ, BlackBerry Quencher; GAPDH, glyceraldehyde-3-phosphate dehydrogenase; LC640, LightCycler Red 640; RSV, respiratory syncytial virus; RT-qPCR, reverse transcription quantitative PCR; s, sense.

### Figure S1. Gating strategy and representative flow cytometry data.

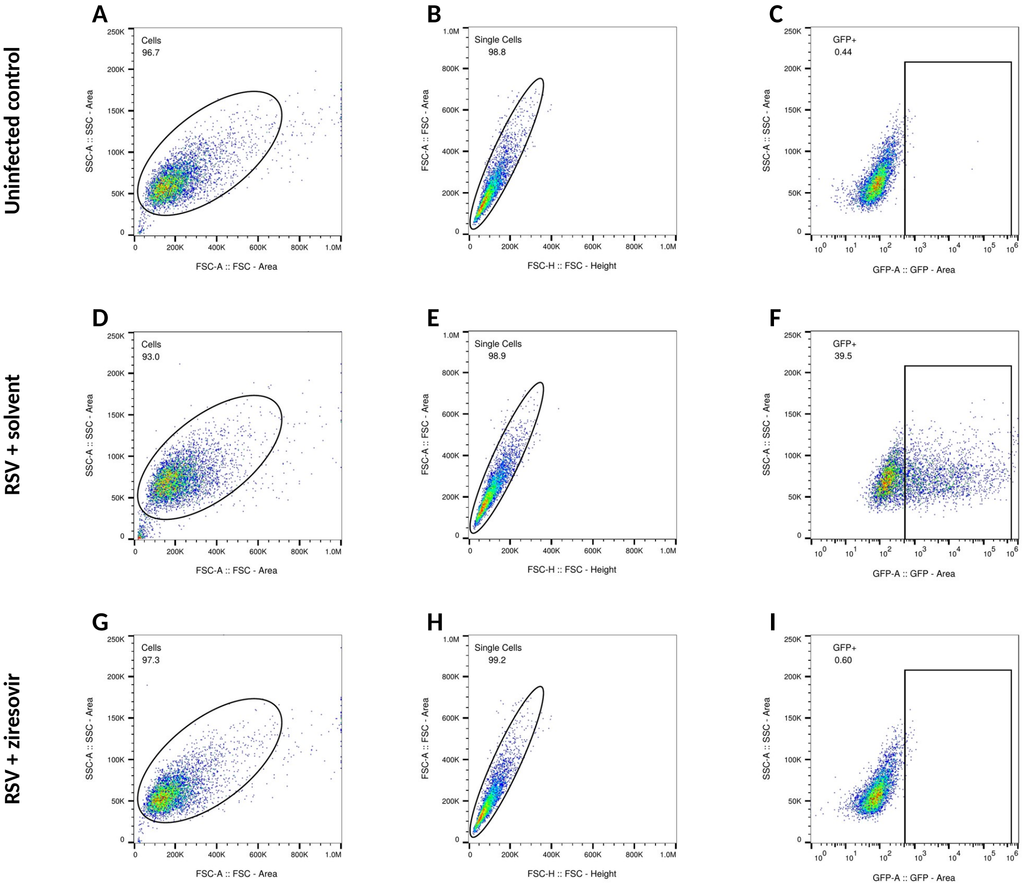


Representative gating strategy. (A, D, G) FSC-A vs SSC-A to select cells and exclude debris; (B, E, H) FSC-H vs FSC-A to select single cells and exclude doublets; (C, F, I) GFP-A vs SSC-A to identify GFP+ cells, with the gate set on uninfected cells and applied unchanged to all samples. Rows show uninfected cells treated with solvent (A–C), cells infected with rHRSV-A-GFP at an MOI of 0.5 and treated with solvent (D–F), and infected cells treated with ziresovir at 1 µM (G–I), all at 48 h post infection. Numbers give the percentage of the parent population. FSC-A, forward scatter area; FSC-H, forward scatter height; GFP, green fluorescent protein; MOI, multiplicity of infection; SSC-A, side scatter area.

**Figure S2. Effect of frequently co-administered non-immunosuppressive drugs on RSV infection in A549 cells.**

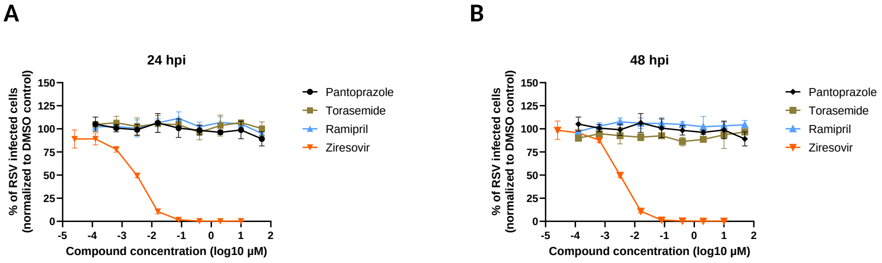


A549 cells were treated with serial dilutions of the respective compound and infected with rHRSV-A-GFP, MOI 0.5. The proportion of RSV-infected cells was quantified by flow cytometry at 24 and 48 h post infection (hpi). Dose–response curves for three commonly co-administered non-immunosuppressive drugs at 24 hpi (A) and 48 hpi (B). The percentage of RSV-infected cells is shown relative to the solvent (DMSO) control. The RSV fusion inhibitor ziresovir was included as an antiviral reference in every experiment. Data are shown as mean ± SD of n = 3 independent experiments. Compound concentrations are given on a log10 scale (µM). hpi, hours post infection; MOI, multiplicity of infection.

**Figure S3. Transcriptional response of A549 cells to prednisolone in the presence and absence of RSV infection.**

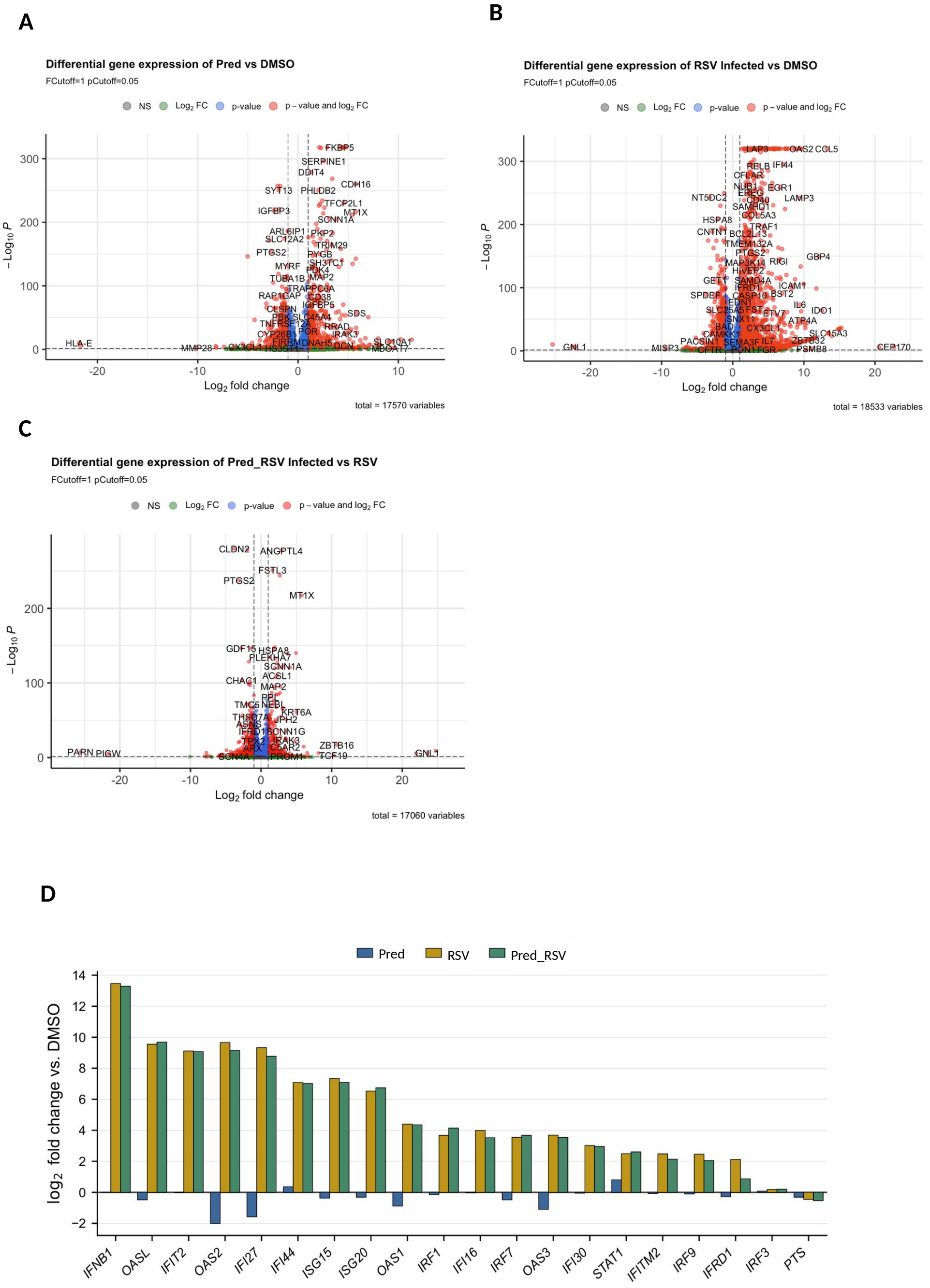

**E**

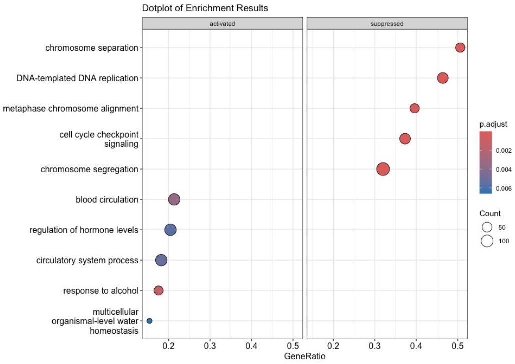


**F**

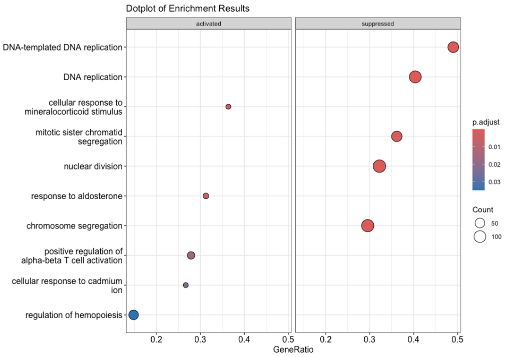


A549 cells were treated with 50 µM prednisolone or solvent (DMSO) and either infected with rHRSV-A-GFP at an MOI of 0.5 or left uninfected, and gene expression was determined by mRNA sequencing 48 h post infection. (A–C) Volcano plots of differentially expressed genes for prednisolone-treated versus solvent-treated uninfected cells (A), RSV-infected versus uninfected solvent-treated cells (B), and prednisolone-treated versus solvent-treated RSV-infected cells (C). Thresholds are $\log_2$ fold-change = 1 and adjusted p-value = 0.05, and genes meeting both criteria are shown in red. (D) $\text{Log}_2$ fold changes of a a predefined panel of type I interferon pathway genes relative to the uninfected solvent control, shown for all three conditions. Genes in this panel are displayed irrespective of statistical significance. (E, F) Gene set enrichment analysis of Gene Ontology biological process terms, shown separately for activated and suppressed gene sets, for the comparisons in (A) and (C). Dot size corresponds to the number of genes in the leading-edge subset and colour to the adjusted p-value. GeneRatio denotes the proportion of enriched genes within the respective term. Data are from n = 3 biological replicates per condition. Differential expression was assessed with DESeq2 (Love et al., 2014) and enrichment analysis with clusterProfiler (Wu et al., 2021).
